# Managing feral cats in an island ecosystem: a spatially explicit individual-based model of population dynamics for optimizing control operations

**DOI:** 10.64898/2026.11.27.769656

**Authors:** Sébastien Devillard, Maé Justicia, Nicolas Guillerault, Clément Clasquin, Blanchard Pierrick

**Affiliations:** Universite Claude Bernard Lyon 1, LBBE, UMR 5558, CNRS, VAS, Villeurbanne, 69100, France; École Pratique des Hautes Études, PSL University, Paris, France; Terres australes et antarctiques françaises, Saint-Pierre, France; Centre de Recherche sur la Biodiversité et l’Environnement (CRBE), UMR 5300, Université de Toulouse, CNRS, IRD, Toulouse INP, Toulouse, France

**Keywords:** Feral cat, Individual-based model, NetLogoR, Evidence-based management, Sustainable invasive species control, Sub-Antarctic Kerguelen island

## Abstract

Feral domestic cats (*Felis silvestris catus*) are among the most damaging invasive predators on oceanic islands worldwide, where they have contributed to the extinction or endangerment of hundreds of native bird populations. In the sub-Antarctic Kerguelen archipelago (southern Indian Ocean), feral cats heavily prey upon the avifauna community, with a newly observed predation behavior on the wandering albatross (*Diomedea exulans*), a vulnerable seabird projected to decline by 2.7–4.5% per year in the absence of cat control. Reducing this impact requires management grounded in quantitative, evidence-based assessment rather than in untested field practice. We developed a spatially explicit individual-based model (SE-IBM), to first simulate feral cat demography and spatial dynamics on the Courbet Peninsula over a ten-year horizon. Secondly, we aimed to identify, from an explicit demographic evidence base, the culling strategy (timing, intensity and spatial coherence) that most efficiently and sustainably reduces cat density, used here as a proxy for predation pressure on the island’s avifauna. The model was parameterized in detail from the literature and from field capture data collected across seven management sites in 2024–2025 (327 cats culled annually, 80% detection rate). Nineteen management scenarios were compared against a no-management baseline and against the current field protocol dedicated mainly to the protection of the wandering albatross (99 stochastic replicates each). The current protocol reduced the overall density by only 1.1% relative to the unmanaged baseline (0.972 vs. 0.983 cats/km²), an ecologically negligible effect attributable to density-dependent demographic compensation. Scenarios combining a continuous broad low-level cull with a short temporal scale seasonal peak in the neighborhood of albatross colonies reduced density by 40.5–44.7% relative to baseline, while uniform continuous culling at 5–10% of the population per bimonthly phase reduced overall density by 88.9– 99.4%. These results demonstrate that only sustained, spatially continuous, high-intensity culling can overcome demographic compensation, and they illustrate how simulation-based, evidence-based approaches may support sound and sustainable long-term management of invasive predators on islands.

## Introduction

Invasive alien species are a major driver of biodiversity loss worldwide. Among invasive vertebrates, mammalian predators are particularly damaging: they are implicated in the extinction or endangerment of more than 700 vertebrate species worldwide and account for 58% of contemporary bird, mammal and reptile extinctions, with insular faunas disproportionately affected (Doherty et al. 2016). The feral cat (*Felis silvestris catus*) — a domestic cat returned to the wild — is among the most widespread and damaging of these invasive predators (Courchamp et al. 2003; Dias et al. 2019). It is implicated in at least 14% of global bird, mammal and reptile extinctions and threatens nearly 8% of species currently listed as critically endangered (Medina et al. 2011), and it is a primary extinction driver for at least 33 insular endemic vertebrates (Nogales et al. 2013). Oceanic islands harbour a disproportionate share of the world’s endemic and threatened vertebrates despite covering only a small fraction of Earth’s land surface (Nogales et al. 2004; Medina et al. 2011), and it is there that the impact of cats is the greatest.

On these islands, cats prey opportunistically on a very broad range of native taxa, birds foremost among them: a review of 72 diet studies across 40 islands worldwide recorded at least 248 prey species, including 113 birds, 29 of which are IUCN-listed as threatened (Bonnaud et al. 2011). Comparable patterns have been documented for other introduced island predators — for example invasive rats, which have driven analogous, well-quantified declines in seabird populations globally (Jones et al. 2008) — underscoring that predation by introduced mammals is a pervasive, recurring threat to island avifaunas rather than a site-specific anomaly. Because the great majority of species affected by invasive predators are insular, and because sustained control and eradication on islands have already produced substantial, measurable conservation gains for hundreds of native populations worldwide (Jones et al. 2016; Glen et al. 2013), managing invasive predators on islands is widely recognized as a global conservation priority (Doherty et al. 2016; Nogales et al. 2013).

Despite this recognized priority, invasive predator control is frequently implemented on the basis of tradition, anecdote or logistical convenience rather than of a rigorous, quantitative assessment of its demographic efficacy (Sutherland et al. 2004). Doherty and Ritchie (2017) showed that lethal control programs for invasive predators can fail, or even backfire, when they do not explicitly account for density-dependent compensation, immigration from unmanaged areas, and disruption of predator social systems — factors that ultimately determine whether a given culling effort will translate into a lasting reduction of predator impact. This gap between management practice and demographic evidence is particularly acute for feral cats: control programs on islands are numerous, but their outcomes are rarely evaluated against a quantitative, mechanistic understanding of population dynamics (Campbell et al. 2011; Nogales et al. 2013). Robust, evidence-based decision-support tools are therefore needed to design culling strategies that are not only locally feasible but also demographically efficient and spatio-temporally optimized due to logistic constraints, so as to achieve sound and sustainable reductions in predator impact.

The sub-Antarctic Kerguelen archipelago illustrates this challenge. Cats were already feeding heavily on burrowing petrels in the 1970s (more than 66% of their diet; Derenne 1976), and the progressive decline of these species has since been associated with cat predation (Weimerskirch et al. 1989; Pontier et al. 2002). Today, small petrels mostly survive on predator – free areas, such as islands in the Gulf of Morbihan (Weimerskirch et al. 1989) and only larger species coexist with cats. Yet, recently (first documented in 2014, Barbraud et al. 2021), cats started to prey upon chicks of wandering albatross, a species listed as Vulnerable by the IUCN. Recent matrix population models indicate that without control, cat predation pressure could drive an annual albatross population decline of 2.7–4.5% (Barbraud et al. 2021), making cat predation on wandering albatross a pressing conservation concern. To address this issue, a field protocol of cat control has been implemented by the managers of the French Southern and Antarctic Lands (TAAF) in the vicinity of the albatross colonies, with culling operations concentrated at a limited number of sites and during the period of risk for albatross chicks (April-May). Although this protocol appears effective for the albatross (Barbraud et al. 2021), by reducing local cat density at the key periods, it is unlikely to reduce cat density at larger spatial and temporal scales, and hence protect the all avifauna, since removed individuals are rapidly replaced through local recruitment and immigration (Devillard et al. 2011; Palmas et al. 2020). Early demographic studies on Courbet documented exponential cat population growth of 55% per year, together with high female fecundity, including up to two litters annually (Derenne 1976; Pontier et al. 2002). Molecular monitoring confirms a “foundation–explosion” scenario — colonization by a small number of founders followed by rapid expansion — with the population stabilizing near carrying capacity since the late 1990s (Pontier et al. 2005; Devillard et al. 2011). Yet population-level demographic models poorly capture the individual heterogeneity (age, sex) and spatial heterogeneity (habitat quality, dispersal) that are decisive for predicting how a given culling strategy will actually perform in the field (Santin-Janin 2010).

This complexity motivates a spatially explicit individual-based model (SE-IBM), a class of models able to translate mechanistic, individual-scale processes — reproduction, survival, dispersal — into emergent, testable population-level predictions that can directly inform management decisions (Railsback and Grimm 2019; Bauduin et al. 2020). Such an approach is essential to counter the strong demographic resilience typical of insular cat populations, in which individuals removed during control campaigns are often rapidly replaced through local recruitment or immigration from unmanaged areas — a phenomenon empirically documented on several other islands, where intensive culling failed to produce a lasting reduction in cat abundance (Palmas et al. 2020; Devillard et al. 2011). SE-IBMs simulate the fates of individuals interacting with one another and/or their environment (Bauduin et al. 2020), incorporating mechanisms at the individual scale (behavioural rules, movement, reproduction) that allow the representation of complex, emergent population-level patterns (Bauduin et al. 2019; Railsback and Grimm 2019).

Building on the framework of Bauduin et al. (2020), we developed an SE-IBM simulating an annual cycle in six bimonthly phases (P1–P6), incorporating reproduction, density-dependent survival, sex-biased dispersal and individual heterogeneity, and we parameterized it in detail from the literature and from field capture data collected across seven sites in 2024–2025. Using this model, we tested 19 contrasting culling scenarios to identify, from an explicit and quantitative evidence base, the combination of timing, intensity and spatial coherence of culling that minimizes global Courbet cat density over ten years — used here as a proxy for predation pressure on the island’s avifauna.

From this framework, and from the density-dependent compensatory mechanisms documented for feral cats elsewhere (Pascal 1980; Gunther et al. 2022), we derived four specific, testable predictions. First, because juvenile survival and female fertility increase as density declines, we predicted that culling scenarios of low intensity or restricted to a single seasonal pulse would fail to produce a lasting reduction in global density regardless of timing, as losses would be rapidly offset by compensatory recruitment. Second, we predicted that culling concentrated during the period of peak population size and reproductive output (the post-birth, summer-survival phase) would outperform culling concentrated in any other phase at equivalent effort, by removing breeding females together with their litters before compensatory recruitment could occur. Third, because the current field protocol operates within spatially bounded management sites close to wandering albatross colonies where cat predation has been documented, we predicted that scenarios distributing culling pressure continuously across the whole simulated area would outperform scenarios of equivalent total effort confined to discrete sites, owing to recolonization through the unmanaged gaps between sites. Fourth, we predicted a non-linear, threshold-like relationship between sustained culling intensity and final density, such that only continuous, high-intensity culling would be able to overcome demographic compensation and achieve an order-of-magnitude reduction in density, whereas moderate increases in effort below this threshold would yield comparatively small gains.

## Materials and methods

### Study system

The data relative to the SE-IBM we developed were collected on the Courbet Peninsula, Kerguelen archipelago (French Southern and Antarctic Lands, TAAF), across seven management sites — Baie Charrier, Cap Cotter, Ratmanoff, Sandwich, Pointe Morne, Pointe Scott and Pointe Suzanne — each covering approximately 7.8 km² (radius = 1.58 km; ∼55 km² in total, 3.9% of the peninsula) (Fig. 1). Spatial resource availability follows a decreasing gradient from the coast toward the interior, being highest along the coastal fringe, where cats benefit from dry soils favourable for denning and high prey abundance, notably European rabbits and seabirds, and to a lesser extent mice whose abundance appears more related to altitude (Derenne 1976; Pontier et al. 2002, Guillerault pers. obs).

**Figure 1.**
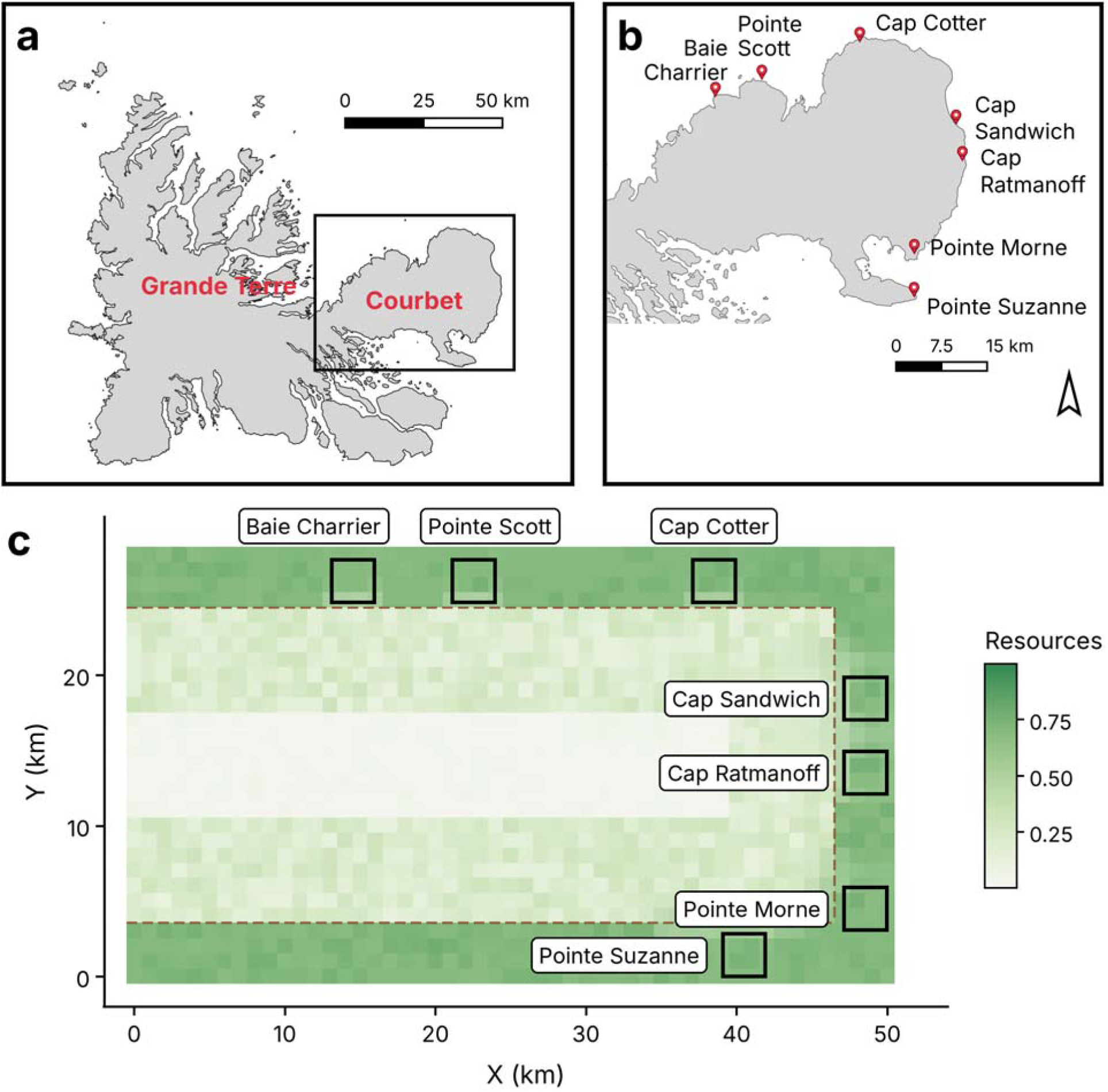
Study area. (a) Location of the Courbet Peninsula within the Kerguelen archipelago. (b) Distribution of the seven management sites corresponding to main wandering albatross colonies. (c) Simplified resource gradient decreasing from the coast toward the interior.

### Model overview

We adapted the SE-IBM framework of Bauduin et al. (2020), implemented with the NetLogoR package (v.1.0.6; Bauduin et al. 2019) in R 4.5.2 (R Core Team), to simulate the life cycle and population dynamics of feral cats on Courbet. Each cat is characterized by a sex, an age (0–8 years, the maximum age recorded at Kerguelen), an age class (kitten < 2.4 months, juvenile 2.4 months–1 year, adult ≥ 1 year), a territory and a reproductive status. The time step is bimonthly, for a total of 60 steps over 10 simulated years, separating the reproductive periods (austral spring–summer) from the period of high winter mortality (Derenne 1976; Pascal 1980). The spatial domain is a regular grid of square cells, each assigned a resource value between 0 and 1. Each year comprises six phases: P1 (September–October, mating and onset of gestation), P2 (November–December, gestation continues), P3 (January– February, second reproductive bout), P4 (March–April, births and summer survival), P5 (May–June, onset of winter) and P6 (July–August, winter survival and annual reset) (Fig. 2). All model parameters, values and literature sources are summarized in Table 1 (full parameter set in Table S1 Supplementary Information 1).

**Figure 2.**
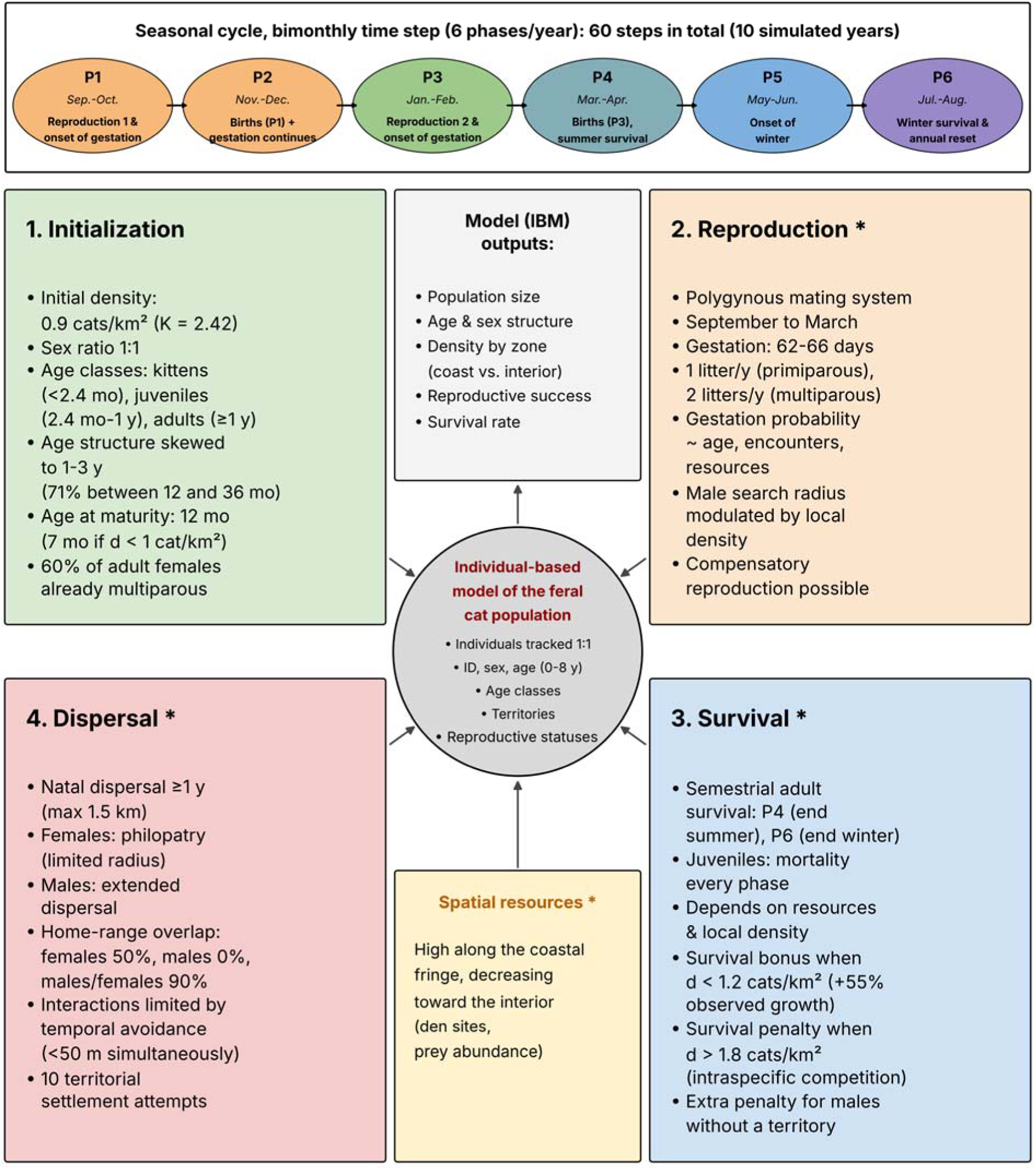
Conceptual diagram of the individual-based model simulating the demographic, spatial and seasonal dynamics of the feral cat population on the Courbet Peninsula. K, carrying capacity (cats/km²); d, cat density (cats/km²); ID, individual identifier. Asterisks (*) indicate processes modulated by spatial resource availability. Adapted from Bauduin et al. (2020).

**Table 1.** Selected parameters of the feral cat population model: values, units, roles and key literature sources. The full parameter list (n = 30 parameters) is provided in Table S1 Supplementary Information 1.

| **Parameter** | **Module** | **Value** | **Unit** | **Key source(s)** |
|---|---|---|---|---|
| Initial density | Initialization | 0.9 | cats/km<sup>2</sup> | Say et al. (2002) |
| Carrying capacity (K) | Initialization / Survival | 2.42 | cats/km<sup>2</sup> | Say et al. (2002); Blanchard et al. (2024); Pontier et al. (2005) |
| Male / female home range | Initialization | 0.30–0.73 / 0.10–0.25 | km<sup>2</sup> | Derenne (1976); Martin et al. (2013); Nottingham et al. (2022); Pascal (1980) |
| Initial sex ratio | Initialization | 50/50 | – | Derenne (1976); Pascal (1980); Van Aarde (1983) |
| Age at maturity (normal / low density) | Reproduction | 12 / 7 | months | Derenne (1976); Pascal (1980); Nottingham et al. (2022) |
| Gestation length | Reproduction | 62–66 | days | Nutter et al. (2004); Pascal (1980) |
| Litter size (primiparous / multiparous) | Reproduction | 3.9 / 4.3 | kittens | Pascal (1980) |
| Pre-weaning / post-weaning survival | Survival | 0.58 / 0.21 | annual prob. | Pascal (1980); Van Aarde (1983); Santin-Janin (2010) |
| Low-density survival bonus threshold | Survival | < 1.2 | cats/km<sup>2</sup> | Derenne (1976); Pascal (1980); Say et al. (2002) |
| High-density survival | Survival | > 1.8 | cats/km<sup>2</sup> | Derenne (1976); Pascal (1980); |
| **Parameter** | **Module** | **Value** | **Unit** | **Key source(s)** |
| penalty threshold |  |  |  | Say et al. (2002) |
| Territoryless-male survival penalty | Survival | ×0.88 | factor | Derenne (1976) |
| Minimum dispersal age | Dispersal | 12 | months | Derenne (1976); Pascal (1980) |
| Female / male / mixed home-range overlap tolerance | Dispersal | 50 / 0 / 90 | % | Derenne (1976) |
| Male search-radius multiplier (low / medium / high density) | Reproduction | ×4 / ×3 / linear decrease to ×1 | factor | Derenne (1976); Martin et al. (2013) [modelling hypothesis] |
| Female post-loss relocation / kitten-detection radius | Dispersal | 1.0 / 0.5 | km | Martin et al. (2013) [modelling hypothesis] |
| Territorial settlement attempts | Dispersal | 10 | attempts | Modelling hypothesis |
| REF management-site radius (model implementation) | Management data | 1.58 (≈7.8 km<sup>2</sup> site) | km | Field data 2024–2025 |
| Annual cull, current field protocol | Management data | 327 (≈46.7/site) | cats/year | Field data 2024–2025 |
| Detection (capture) rate | Management data | 80 | % | Field data; Nogales et al. (2004) |

### Population initialization

Sexual maturity is reached at 1 year, except for females at low density (< 1.0 cat/km²), which may reproduce from 7 months (Pascal 1980). Initialization favoured younger age classes (1–3 years) over older individuals (4–8 years), with a balanced sex ratio across age classes (Derenne 1976; Van Aarde 1983). Initial density was set to the median of the range reported for Courbet by Say et al. (2002) (0.9 cats/km²), and carrying capacity to 2.42 cats/km² (Say et al. 2002; Pontier et al. 2005). Individuals corresponding to this initial population density value were initially distributed uniformly, without taking account of the distribution of resources, in order to initialize the model as neutrally as possible.

### Reproduction

The model assumes a classic felid polygynous mating system: female reproduction is limited by resource availability, whereas male reproduction is limited by access to resources and mates (de Oliveira et al. 2022; Nottingham et al. 2022). Females are sedentary during rearing, whereas males actively search for multiple partners (Barbraud et al. 2021; Nottingham et al. 2022). The breeding season extends from September to March, with birth peaks in October–November and January–February (Derenne 1976; Pascal 1980). A female reproductive status distinguishes primiparous from multiparous females (Pascal 1980), and gestation probability is a function of age, encounter rate and local resources (Table 1), gestation probability being higher with more resources along the coast. To ensure a realistic starting point, 60% of adult females were initialized with an active litter counter, simulating a population already engaged in its annual reproductive cycle (Pascal 1980; Derenne 1976). The male search radius is modulated by local density through a multiplicative factor, amplified at low density to simulate the increased roaming documented by Derenne (1976) and Martin et al. (2013), and progressively reduced as the population approaches carrying capacity.

### Survival

Semestrial adult survival is applied at the end of the austral summer (phase 4) and winter (phase 6). Juveniles experience mortality at every phase owing to sustained vulnerability (Derenne 1976; Pascal 1980). Adult survival incorporates a multiplicative factor linked to local resources, reflecting the coast–interior gradient with higher survival close to the coast (Derenne 1976). Dynamics are density-dependent: below a low-density threshold, a survival bonus reproduces the 55% growth rate observed during colonization (Derenne 1976; Pascal 1980); above a high-density threshold, intraspecific competition increases mortality (Derenne 1976). Males without an established territory suffer an additional survival penalty, simulating the risks of movement through arid areas in winter (Derenne 1976; Santin-Janin 2010).

### Dispersal

Natal dispersal concerns individuals ≥ 1 year old, moving from their birth site toward a stable breeding area (Greenwood 1980; Pascal 1980). Females remain close to their natal home range (philopatry), whereas males disperse further, characteristic of polygynous felids (de Oliveira et al. 2022). Although male home ranges overlap spatially owing to resource abundance, individuals maintain strict social exclusion, with frequent aggressive encounters reflecting intense competition for mate access (Derenne 1976). A 50% home-range overlap tolerance is applied among females, allowing the simulation of family-group formation in resource-rich coastal areas (Derenne 1976).

### Field data and preliminary analyses

Ninety-five percent confidence intervals for the sex ratio and age structure of culled cats were computed across the seven study sites (Table S2 Supplementary Information 1). Males were slightly more frequent (54–69%), with no significant imbalance except at Sandwich; a 50/50 sex ratio was therefore retained as the baseline assumption for culling. Age structure was homogeneous and dominated by adults (57–100%), with roughly one-third juveniles at most sites, a proportion incorporated into the model. Kruskal–Wallis tests on field capture data found no significant difference in total captures between sites (H = 8.27, p = 0.08) or between phases (H = 3.66, p = 0.60), so the model does not distinguish sites individually. A reference scenario (REF), corresponding to the management strategy currently applied across the seven sites in 2024–2025 to protect the wandering albatross, through cat control in the vicinity of colonies (and not designed to reduce overall cat density on the peninsula), served as the positive control; a no-management scenario (baseline) served as the negative control. The estimated annual cull was 327 cats (≈ 46.7 cats/site/year), based on 2024–2025 data, distributed across three annual intervention sessions in proportion to their duration (18 days total): session 1 (February–March, 4 days, 10.4 captures/site) and sessions 2–3 (7 days each, 18.2 captures/site). Detection (capture) rate — the proportion of cats present in the management site that are actually captured, given mobility constraints and trap limitations — was fixed at 80%, consistent with field observations and monitoring practice for wild felids (Nogales et al. 2004).

### Management scenarios

Eighteen alternative culling scenarios were tested in addition to the two references (Table 2). Group S1 (six variants, S1-P1 to S1-P6) applies the entire annual quota (≈ 46 cats/site) within a single seasonal phase, to identify the optimal timing of a single campaign. S2 tests minimal continuous pressure (1%/phase) across the full annual cycle. S3 (six variants) combines a continuous 1%/phase background cull with a 5% peak whose timing varies among phases, to examine the interaction between background pressure and peak timing. S4 superimposes the 1%/phase background (in P1, P2 and P6) on the current field protocol dedicated to the protection of wandering albatross (P3–P5), representing maximal combined effort. Finally, S_rate tests three uniform intensities (5%, 8% and 10% per phase, applied across all phases) to characterize the dose–response relationship between culling rate and demographic reduction.

**Table 2.** Structure and parameterization of the 19 simulated culling scenarios. Intensity of intervention is expressed per bimonthly phase (P1–P6); “field” indicates the current field-protocol intensity applied at the corresponding sites (7.8 km² sites, radius = 1.58 km).

| **Scenario** | **Description** | **P1** | **P2** | **P3** | **P4** | **P5** | **P6** |
|---|---|---|---|---|---|---|---|
| **No management — baseline** |  |  |  |  |  |  |  |
| Baseline | No culling | – | – | – | – | – | – |
| **REF — current field protocol** |  |  |  |  |  |  |  |
| REF | 7.8 km<sup>2</sup> sites \| phases P3–P4–P5 | – | – | field | field | field | – |
| **S1 — single quota, variable timing** |  |  |  |  |  |  |  |
| S1-P1 | Single quota in P1 | ~46 | – | – | – | – | – |
| S1-P2 | Single quota in P2 | – | ~46 | – | – | – | – |
| S1-P3 | Single quota in P3 | – | – | ~46 | – | – | – |
| S1-P4 | Single quota in P4 | – | – | – | ~46 | – | – |
| S1-P5 | Single quota in P5 | – | – | – | – | ~46 | – |
| S1-P6 | Single quota in P6 | – | – | – | – | – | ~46 |
| **Scenario** | **Description** | **P1** | **P2** | **P3** | **P4** | **P5** | **P6** |
| **S2 — minimal continuous pressure** |  |  |  |  |  |  |  |
| S2 | 1%/phase background (all phases) | 1% | 1% | 1% | 1% | 1% | 1% |
| **S3 — continuous background + variable peak** |  |  |  |  |  |  |  |
| S3-P1 | 1% background + 5% peak in P1 | 5% | 1% | 1% | 1% | 1% | 1% |
| S3-P2 | 1% background + 5% peak in P2 | 1% | 5% | 1% | 1% | 1% | 1% |
| S3-P3 | 1% background + 5% peak in P3 | 1% | 1% | 5% | 1% | 1% | 1% |
| S3-P4 | 1% background + 5% peak in P4 | 1% | 1% | 1% | 5% | 1% | 1% |
| S3-P5 | 1% background + 5% peak in P5 | 1% | 1% | 1% | 1% | 5% | 1% |
| S3-P6 | 1% background + 5% peak in P6 | 1% | 1% | 1% | 1% | 1% | 5% |
| **S4 — maximal combined effort** |  |  |  |  |  |  |  |
| S4 | 1% background + field protocol P3–P5 | 1% | 1% | field | field | field | 1% |
| **S_rate — dose–response relationship** |  |  |  |  |  |  |  |
| S_rate 5% | Uniform 5%/phase | 5% | 5% | 5% | 5% | 5% | 5% |
| S_rate 8% | Uniform 8%/phase | 8% | 8% | 8% | 8% | 8% | 8% |
| S_rate 10% | Uniform 10%/phase | 10% | 10% | 10% | 10% | 10% | 10% |

### Model implementation details

Several individual-scale mechanisms were parameterized to reproduce specific behavioural patterns documented in the literature. The male search radius used during mate encounter was multiplied by a factor of 4 when local density fell below 0.5 cats/km² and by a factor of 3 below 1.2 cats/km², declining linearly toward a factor of 1 as density approached carrying capacity — a modelling assumption calibrated to reproduce the increased roaming behaviour described qualitatively by Derenne (1976) and Martin et al. (2013) without being directly estimated from their data (Table 1). Following the loss of a litter, females were allowed to relocate within a 1.0 km radius and to detect surviving kittens within 0.5 km of their previous den, reflecting active post-loss search behaviour consistent with GPS-tracking observations of Kerguelen cats (Martin et al. 2013). During dispersal and territorial settlement, individuals made up to 10 territory-placement attempts before being assigned to the nearest available cell, a modelling assumption representing behavioural plasticity in territory acquisition under spatial constraint. In the model, the current field protocol (REF) was implemented as a circular management site of 7.8 km² per site (radius = 1.58 km), applied during phases P3–P5, matching the spatial footprint of real capture operations reported for 2024–2025 (Table 2).

### Model outputs and simulation design

Each scenario was replicated 99 times to capture demographic and environmental stochasticity. Model outputs comprised population size, age and sex structure, survival rate, and density by area (coastal vs. interior). Scenario performance was assessed from the mean final density at year 10 and its 95% confidence interval (CI), expressed relative to both the unmanaged baseline and the current field protocol (REF). Scenarios, or tiers of scenarios, were considered to differ in a statistically supported and ecologically robust manner when their 95% CIs, derived from the 99 stochastic replicates, did not overlap — a conservative and transparent decision criterion consistent with the emphasis on quantitative, evidence-based comparison that motivated this study (Sutherland et al. 2004).

## Results

Over ten years of simulation (n = 99 replicates), the unmanaged (baseline) population density reached 0.983 cats/km² (95% CI: 0.933–1.050), confirming population stability at a level close to the initial density (0.9 cats/km²) and to the carrying capacity assumed in the model (2.42 cats/km²). This stability reflects the combined action of the survival and reproduction density-dependence rules built into the model (Table 1): as density approaches carrying capacity, the survival bonus associated with low density and the compensatory reproduction of young females are progressively suppressed, so that the simulated population settles into an equilibrium rather than continuing to grow or decline. The current field protocol (REF) dedicated to the protection of wandering albatross yielded a final density of 0.972 cats/km² (95% CI: 0.918–1.037), a reduction of only 1.1% relative to baseline; the two confidence intervals overlapped almost entirely, indicating that the effect of the current field protocol, once averaged over the whole simulated population, cannot be distinguished from the absence of any management.

The 19 alternative scenarios did not form a continuum of intermediate outcomes between these two extremes but instead separated into three clearly distinct efficacy tiers, visible as three well-separated clusters of points in Fig. 3, whose 95% confidence intervals did not overlap across tiers.

**Figure 3.**
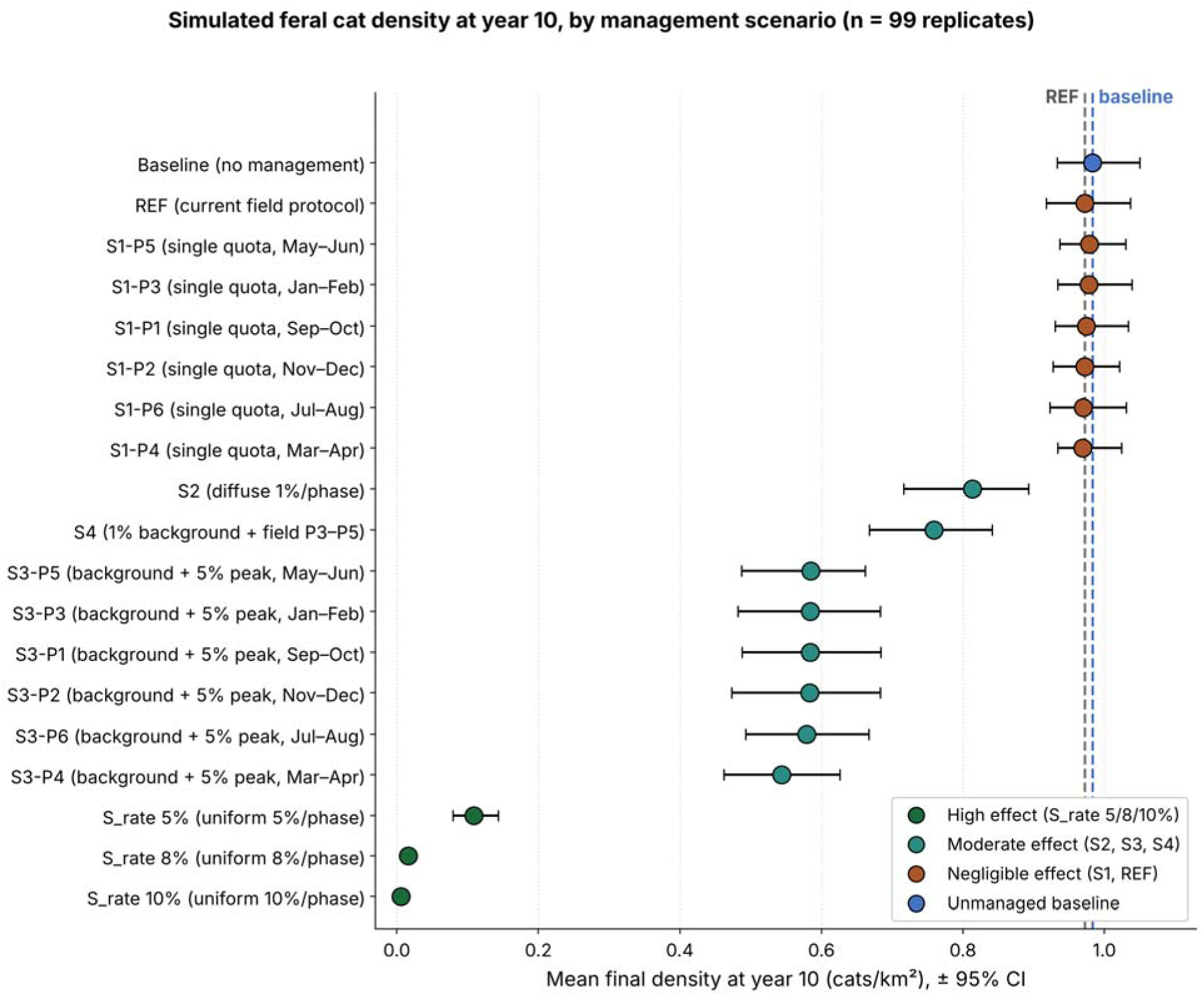
Scenario efficacy: mean (± 95% CI) simulated cat density at year 10 for each of the 19 scenarios plus the two references (n = 99 replicates), ordered by decreasing final density. Point colour indicates the efficacy tier identified in the Results: brown, negligible effect (S1, REF); teal, moderate effect (S2, S3, S4); dark green, high effect (S_rate 5/8/10%). Dashed vertical lines mark the unmanaged baseline (blue) and the current field protocol (grey). Values are given in Table S3 Supplementary Information 1.

The first tier, of negligible effect (< 2% reduction vs. baseline), grouped the six S1 variants together with REF. Regardless of which single phase received the entire annual quota (P1 through P6), final densities remained tightly clustered between 0.969 and 0.979 cats/km² (–0.3% to +0.7% relative to REF), with confidence intervals overlapping baseline in every case. This uniformity across S1 variants is itself informative: it shows that concentrating a fixed, moderate annual quota (≈46 cats/site) into a single seasonal pulse produces essentially the same, negligible long-term outcome irrespective of when in the annual cycle that pulse occurs. In other words, timing alone cannot compensate for an insufficient overall level of effort, because the population recovers between successive annual pulses through the same recruitment and immigration processes that buffer it against the current field protocol.

The second tier, of moderate efficacy, comprised S2, S4 and the six S3 variants, and showed a much clearer separation from tier 1 (final densities of 0.544–0.813 cats/km², i.e. 17–45% below baseline) with, in turn, a more internally structured pattern than tier 1. S2 (a minimal, continuous 1%/phase background removal applied across the whole simulated area) reached 0.813 cats/km² (95% CI: 0.716–0.893; –17.3% vs. baseline, –16.4% vs. REF) — a modest but clearly detectable effect, distinguishing continuous low-intensity pressure from the punctual pulses of tier 1 even at a comparable, or lower, total annual effort. Superimposing the current field protocol on this same background (S4) improved the outcome only moderately, to 0.759 cats/km² (95% CI: 0.668–0.841; –22.8% vs. baseline, –21.9% vs. REF), despite combining two active interventions; this indicates that simply layering the existing, spatially bounded field protocol onto a background cull yields diminishing returns, presumably because the field protocol’s circular management sites (7.8 km² per site) leave large unmanaged gaps between sites through which the population can be replenished. By contrast, all six S3 variants — which pair the same 1%/phase background with a spatially unbounded 5% peak applied across the entire simulated domain rather than only within the REF sites — converged on markedly lower final densities (0.544–0.585 cats/km², i.e. 40.5–44.7% below baseline and 39.8–44.0% below REF), roughly double the reduction achieved by S4 despite comparable or lower total culling intensity. This contrast between S3 and S4 suggests that the spatial extent over which culling pressure is applied, and not only its intensity, seasonal timing or total annual quota, is a key determinant of long-term efficacy. Within the S3 family, five of the six peak-timing variants (P1, P2, P3, P5, P6) produced closely similar final densities (0.579–0.585 cats/km²), with broadly overlapping confidence intervals, indicating that the precise timing of the seasonal peak is largely interchangeable across most of the annual cycle. The exception was S3-P4 (peak culling concentrated in March–April, coinciding with post-birth and summer-survival processes), which reached a distinctly lower final density of 0.544 cats/km² (95% CI: 0.462–0.626) — a further ∼7% reduction relative to the other five S3 variants — identifying phase P4 as the single most sensitive intervention window among all scenarios tested at moderate effort.

The third and most effective tier comprised the three uniform, continuous S_rate scenarios (> 88% reduction vs. baseline), which stood well apart from every other scenario tested. Increasing the per-phase culling rate applied uniformly across the whole annual cycle produced a markedly non-linear, accelerating decline in final density: S_rate 5% reached 0.109 cats/km² (95% CI: 0.079–0.143; –88.9% vs. baseline), S_rate 8% reached 0.016 cats/km² (95% CI: 0.009–0.025; –98.4%), and S_rate 10% reached 0.006 cats/km² (95% CI: 0.004–0.008; –99.4%), essentially the extinction of the simulated population. The roughly seven-fold drop in density between the 5% and 8% scenarios, followed by a further three-fold drop between 8% and 10%, is much larger than the corresponding two- to three-percentage-point increases in per-phase culling rate, indicating that once continuous culling pressure exceeds the threshold at which density-dependent compensation can no longer replace losses, additional effort yields disproportionately large further reductions rather than the diminishing returns typically expected under simple proportional harvesting. This threshold-like response is consistent with the collapse of the survival and reproduction bonuses that operate only while the population remains close to, or below, the low-density thresholds defined in the model (Table 1): once culling drives density persistently below these thresholds, the compensatory mechanisms that stabilize the population under lighter management pressure can no longer operate.

Overall, these results show that final density at year 10 is governed primarily by the total intensity and spatial extent of culling sustained across the full annual cycle, with the timing of a seasonal peak (tier 2) or the transition to a genuinely continuous, spatially unbounded regime (tier 3) acting as secondary but non-trivial modulators of outcome within each effort level. The narrow confidence intervals within tiers, together with the absence of overlap between tiers across all 99 stochastic replicates, indicate that this three-tier structure is a robust feature of the simulated dynamics rather than an artefact of sampling variability. These results allow each of the four a priori predictions formulated in the Introduction to be evaluated directly.

The first prediction — that low-intensity or single-pulse culling, including the current field protocol, would fail to produce a lasting reduction in density regardless of timing — was supported: all six S1 variants and REF fell within the same negligible-effect tier, with final densities statistically indistinguishable from the unmanaged baseline irrespective of which phase received the culling effort. The second prediction — that culling concentrated during the period of peak population size and reproductive output (phase P4) would outperform culling concentrated in any other phase at equivalent effort — was also supported, although the effect was more modest than the tier-level differences: S3-P4 achieved a further ∼7% reduction relative to the other five S3 variants, identifying phase P4 as the single most sensitive intervention window without qualitatively changing the outcome of the S3 family as a whole. The third prediction — that culling pressure distributed continuously across the whole simulated area would outperform equivalent effort confined to spatially bounded management sites — was clearly supported by the contrast between S3 and S4: despite comparable or lower total culling intensity, the spatially unbounded S3 scenarios achieved roughly twice the reduction obtained by S4, whose peak effort remained confined to the REF management sites. The fourth prediction — that of a non-linear, threshold-like relationship between sustained culling intensity and final density — was likewise supported by the S_rate dose–response series, in which final density fell by a factor of ∼7 between the 5% and 8% per-phase scenarios and by a further factor of ∼3 between 8% and 10%, disproportionate to the two- to three-percentage-point increases in culling rate. None of the four predictions was refuted by the simulations; together, they indicate that both the qualitative ranking of scenarios and the underlying compensatory mechanism inferred a priori from the literature (Pascal 1980; Gunther et al. 2022) are consistent with the emergent dynamics of the fitted model.

## Discussion

All four predictions formulated in the Introduction were supported by the simulations (see Results): low-intensity or single-pulse culling failed to durably reduce density regardless of timing; culling concentrated during the peak population and reproductive-output phase (P4) outperformed other timings; spatially continuous culling outperformed effort confined to bounded management sites; and the relationship between sustained culling intensity and final density was markedly non-linear. This consistency between a priori, literature-derived expectations and emergent model behaviour strengthens confidence that the mechanisms built into the model — density-dependent compensation, spatially structured recolonization — capture the processes most relevant to feral cat management on Courbet, and it provides the basis for the more detailed interpretation developed below. The unmanaged density estimated by our model (0.983 cats/km²) falls within the range of 0.44–2.42 cats/km² reported for the Courbet Peninsula by Say et al. (2002). The stability of the simulated population over ten years is consistent with a “foundation–explosion” dynamic followed by regulation near carrying capacity (Pontier et al. 2005; Devillard et al. 2011). Model realism is further supported by its reproduction of demographic features observed in the field, notably an age structure dominated by adults.

Our results reveal three clearly distinct efficacy tiers, separated by non-overlapping confidence intervals across the 99 stochastic replicates and therefore statistically robust. The first groups high-intensity continuous culling scenarios (S_rate 5%, 8% and 10%), bringing final density down to 0.006–0.109 cats/km². The second comprises scenarios combining a diffuse background with a concentrated peak (S3, S4), with final densities of 0.544–0.759 cats/km². The third and least effective tier groups punctual or weak diffuse culling (S1, S2, REF), with final densities remaining close to carrying capacity (0.813–0.979 cats/km²).

The current field protocol (REF) produced only a marginal reduction in final density (–1.1% vs. baseline), reflecting its limited demographic efficacy at the scale of the whole peninsula. This result is not surprising: the current protocol is designed to meet a colony-level conservation objective for a single species (see the paragraph on the wandering albatross below), and not to reduce overall cat density on the Courbet Peninsula. Its benefits, which may extend to other bird species breeding near the managed colonies, are therefore expected to be local, and a peninsula-scale density criterion is not the one for which it was designed. This should not be interpreted as evidence that the field protocol lacks value, but rather as a limitation of extrapolating small-scale field practice to a larger context. The REF protocol is calibrated for a local context in which culling pressure can suffice to keep a population under control, but becomes insufficient when the starting population is larger and recolonization/compensation dynamics are stronger. This limitation arises because local recruitment — stimulated by improved juvenile survival at low density — absorbs culling losses (Devillard et al. 2011), keeping the population near carrying capacity. In other words, the REF protocol produces a detectable effect locally but is insufficient in intensity and duration to reverse population dynamics at the peninsula scale.

These findings illustrate the practical value of evidence-based, model-informed approaches to invasive predator management. Field control programs are often maintained, and perceived as effective, on the basis of the number of animals removed rather than of a demonstrated demographic impact (Sutherland et al. 2004; Doherty and Ritchie 2017). The current field protocol removes several hundred cats annually and constitutes a genuine, active management effort, yet our simulations show that it leaves the underlying population trajectory essentially unchanged at the scale of the peninsula. Without an explicit, mechanistic population model able to project culling effort forward against demographic compensation and recolonization, this discrepancy between apparent management activity and actual population-level outcome would likely remain undetected. This underscores the value of coupling invasive predator control with quantitative, evidence-based population modelling before scaling up, reallocating, or justifying limited management resources (Doherty and Ritchie 2017; Campbell et al. 2011).

Seasonal timing played an important, though secondary, role relative to overall effort. Strategies combining a diffuse background with an intervention peak were the most efficient among moderate-effort scenarios, limiting both spatial recolonization and the production of new individuals. S3-P4 emerged as the best compromise: the diffuse background limits spatial recolonization, while the peak intervention in phase P4 targets the population when numbers are maximal following summer births (Devillard et al. 2011). Miller et al. (2014) similarly found that only a sustained culling pressure of 20% every six months achieves durable reduction in demographically open populations.

The three continuous culling scenarios (S_rate 10%, 8%, 5% per phase) stood apart from all other tested scenarios, with ten-year density reductions of –88.8% to –99.4% relative to the field protocol. Venning et al. (2021), using a stochastic model applied to Kangaroo Island (Australia), estimated that a single-phase cull removing at least 0.35 of annual population size would reduce the final population to 10% of its initial size, but noted that such programs are rarely sustainable outside well-delimited island contexts, owing to resource constraints and immigration from adjacent unmanaged areas. These high-intensity scenarios should therefore be regarded as achievable only under strict conditions rather than as an immediately deployable protocol.

The logistical feasibility of these high-efficacy scenarios must be assessed against the effort documented for successful, sustained feral cat removal elsewhere. Cats have been eradicated from at least 48 islands worldwide, but three-quarters of these campaigns targeted islands ≤5 km², and only about one-fifth exceeded 10 km² (Nogales et al. 2004): eradication effort per unit area rises sharply with island size, because detection probability declines and access becomes harder as cats persist at low density (Parkes et al. 2014). On Ascension Island (97 km²), feral cats were eradicated within two years using a combination of poison baiting and live trapping (Ratcliffe et al. 2010). On Macquarie Island (128 km²), a dedicated eradication program conducted over six years (1996–2002), following 22 years of prior control, required 6,298 field days and 216,574 trap-nights, and succeeded only once staff numbers were increased at critical periods and access to remote terrain improved (Robinson and Copson 2014). On Marion Island (290 km²), eradication took close to two decades, combining biological control with a host-specific virus, intensive night hunting (872 cats shot over 14,725 hours), and live trapping once hunting alone became insufficient to maintain the population decline (Bloomer and Bester 1992). The largest successful island cat eradication to date, on Dirk Hartog Island (630 km²), relied on aerial baiting, a technique that has proved effective in Australia but remains largely untested for the seabird- and rabbit-rich sub-Antarctic context of Kerguelen, where non-target risks to native species are poorly characterized (Algar et al. 2020). Scaled to the 1,400 km² Courbet Peninsula, the S_rate scenarios identified here as demographically most effective would demand an effort at least an order of magnitude greater than any cat removal program completed to date, and are therefore unlikely to be logistically deployable across the whole peninsula under current staffing levels, even though they remain informative as an upper bound on achievable efficacy.

Between a logistically unrealistic peninsula-wide high-intensity cull and a locally reactive, demographically negligible protocol, the moderate-effort scenarios identified here (S3, S4) offer a more logistically sustainable compromise. These combine a modest, low-cost continuous background effort (1% of the local population removed per bimonthly phase, i.e. roughly six brief interventions per year at very low individual effort per site) with a single, more intensive campaign concentrated in the March–April window. In practical terms, maintaining such a background presence would require a small, permanently available field team able to rotate across the seven sites year-round, complemented by a larger seasonal reinforcement concentrated over a six-to-eight-week period, drawing on TAAF’s existing rotating field-agent workforce rather than requiring a standing, dedicated team of the size deployed for large-island eradications elsewhere (e.g. Robinson and Copson 2014). This staffing profile would deliver a 40–45% reduction in density — an order of magnitude greater than the current protocol — without the near-continuous, high-intensity effort that the S_rate scenarios would require. Maintaining spatial coherence between managed sites, so as to avoid gaps that create corridors for recolonization, is likely to matter as much as the total number of field days invested, consistent with the finding that the spatially coherent S3 scenarios substantially outperformed the S1 scenarios despite comparable total annual effort.

The scenarios compared here do not require the same effort and therefore do not have the same logistical and financial cost, which should be kept in mind when interpreting their ranking. The most effective scenarios (S_rate) imply culling 5–10% of the population per phase throughout the annual cycle and across the whole area, which would translate into a very large number of field days, trained personnel, field logistics and budget in a remote sub-Antarctic setting. The moderate scenarios (S2, S3, S4) rely on a continuous background effort (1% of the population per phase) plus, for S3 and S4, a seasonal peak or the current field protocol, and therefore require a permanent presence in the field throughout the year. The single-pulse scenarios (S1) concentrate a moderate annual quota (≈46 cats/site) in one phase, at an effort comparable to the current protocol but with a negligible effect. Implementing any of the best-performing scenarios would therefore not be straightforward and would require a substantial, sustained commitment. Our results should accordingly be read as directions toward which management could tend, rather than as ready-to-apply prescriptions: the level of culling that can actually be achieved will ultimately depend on the human and financial resources that can be mobilized, and the scenario to be preferred will be the one offering the best compromise between demographic efficiency and the means available. A formal cost-effectiveness analysis, based on field estimates of the cost per cat removed, would be a natural next step (Venning et al. 2021).

Scenarios S1 (single-phase, punctual culling) and S2 (diffuse, 1%/phase) produced only marginal to modest reductions. This limited efficacy reflects demographic compensation: declining density reduces competition for resources and territories, releasing reproductive capacity previously constrained. In feral cats, sexual maturity can be reached as early as 7 months in females under favourable conditions, versus 12 months when high density and food limitation delay puberty (Pascal 1980). In a controlled urban experiment, even with more than 70% of females sterilized, density reduction was accompanied by a 21.4% compensatory increase in kitten numbers in treated areas (Gunther et al. 2022), leading the authors to conclude that management must be high-intensity, continuous and spatially contiguous to be effective.

Among the S3 scenarios, the peak positioned in phase 4 (March–April) was the most effective, coinciding with the period of births and summer survival: removing individuals at this stage maximizes demographic impact by simultaneously eliminating breeding females and their litters. Phases 1 and 2, although targeting mating and early gestation, offered no additional demographic advantage, as compensatory recruitment absorbed culling losses before numbers reached their seasonal maximum.

The current protocol aims to reduce cat predation on albatross chicks within colonies during the period of greatest vulnerability, rather than to reduce cat density across the peninsula all year round. Evidence indicates that this local approach can be effective: Barbraud et al. (2021) reported an increase in wandering albatross breeding success at Pointe Morne (Fig. 1) from 26% before cat control to 80% after intervention. Moreover, Blanchard et al. (2024) reported that predation risk was associated with nest location rather than cat abundance around the nest.

Consistent with this result, both Barbraud et al. (2021) and Blanchard et al. (2024) strongly suggested that predation on albatross chicks involved a small number of specialist cats. From a spatial perspective, the key to reducing chick predation is therefore not necessarily to reduce cat density, at either the peninsula or the colony scale, but rather to remove the individuals responsible for this predation. As long as these specialists cannot be identified and selectively removed, however, substantially reducing cat density within and around colonies should both increase the likelihood of removing them and slow the process of density-dependent demographic compensation. From a temporal perspective, control efforts should focus on reducing cat density particularly in April–May, i.e. during the first weeks after chicks become thermally independent and are left unattended. No cat predation has been reported during the egg or brooding stages (Blanchard et al. 2024), and predation on older chicks is probably less frequent, so that a rebound of the cat population after the vulnerable period may be accepted. At the two-month resolution of the model, the risk window overlaps April (the second month of P4, March–April) and May (the first month of P5, May–June). Culling in P4 was the most efficient for reducing overall cat density (S3-P4: 0.544 cats/km², versus 0.579–0.585 cats/km² for the other peak timings), so that the beginning of the risk period coincides with the phase when each cat removed has the largest demographic payoff, whereas culling in P5 was as efficient as culling in the phases outside the risk period (S3-P5: 0.585 cats/km²; S3-P1, P2, P3 and P6: 0.579–0.584 cats/km², with overlapping confidence intervals). Concentrating culling effort just before and during this window thus appears coherent. These conclusions nevertheless rest on a model that does not represent albatross chicks or the exact dates of the risk period, that cannot resolve differences within a two-month phase, and whose outputs, based on the density at the end of the simulation, do not describe the intra-annual variation of density that would be needed to test this logic directly. A genuine improvement of the current protocol for the albatross would therefore require going beyond the peninsula-wide density used here: computing cat densities, and in particular their intra-annual variation, in the areas surrounding the colonies, where the protocol operates and where predation occurs, would show whether density actually falls near the colonies at the time of the culling peaks, how long this reduction lasts before the population rebounds, and whether the lowest densities coincide with the period of risk for the chicks (April–May). These intra-annual local densities should then be coupled, within a predator–prey model, with the local demography of the albatross (breeding success, chick survival and, ultimately, population growth), so as to quantify how much a given level of local cat control translates into albatross demographic gains, to identify the minimum effort needed around colonies, and to compare protocols on the outcome that matters for conservation, the albatross population trajectory, and not solely on cat density. The scenario comparison presented here should be viewed as a first step in that direction.

The absence of seasonal resource variation is the main limitation of the model. Under natural conditions, prey availability varies throughout the year and influences both survival and reproduction (Derenne 1976; Santin-Janin 2010). Winter food stress, driven by the departure of migratory seabirds, likely increases cats’ reliance on rabbits and could increase vulnerability to trapping during phase 6, as food-stressed individuals become less wary (Derenne 1976). In addition, the model simplifies territorial reorganization: removal of individuals creates a “vacuum effect”, triggering rapid recolonization by immigrants from unmanaged areas (Devillard et al. 2011; Blanchard et al. 2024). These limitations do not invalidate our comparative conclusions, given the stable hierarchy among efficacy tiers and non-overlapping confidence intervals across replicates.

More broadly, our results align with a growing body of evidence that sound and sustainable management of invasive predators on islands requires sustained, spatially continuous effort rather than intermittent or spatially fragmented intervention. Empirical support for this conclusion comes from New Caledonia, where an intensive 38-day culling campaign removed an estimated 44% of a feral cat population over 10.6 km², yet camera-trap monitoring showed a full return to pre-culling abundance within three months, driven by immigration from adjacent unmanaged areas (Palmas et al. 2020) — a field-observed vacuum effect that closely mirrors the compensation and recolonization dynamics captured by our model. At the same time, global syntheses show that invasive mammal eradication and sustained control on islands, when adequately resourced and maintained, have already produced substantial, measurable conservation gains for hundreds of native island populations worldwide (Jones et al. 2016; Glen et al. 2013), underscoring that the high-intensity, continuous management identified here as necessary is neither unprecedented nor unattainable, but does require a level of sustained commitment that intermittent field campaigns, however well-intentioned, cannot provide (Nogales et al. 2013).

The challenges identified here extend beyond the case of Kerguelen: feral cats threaten native fauna, birds foremost among them, on oceanic islands worldwide, and the same trade-off between demographic efficacy and logistical feasibility recurs across very different geographic and socio-economic contexts. In the sub-Antarctic, comparable predator-management dilemmas apply to Marion, Macquarie and other seabird islands (Bloomer and Bester 1992; Robinson and Copson 2014). In warmer, more accessible archipelagos — the Canary Islands, Baja California, the Mediterranean and the tropical Pacific and Indian Ocean islands reviewed by Bonnaud et al. (2011) and Nogales et al. (2013) — cat management additionally has to contend with permanent human settlement, owned and semi-owned cat populations, and the social acceptability of lethal control (Campbell et al. 2011; Palmas et al. 2020). Spatially explicit, individual-based approaches such as the one developed here are readily transferable to these other systems wherever field capture or genetic data are available to parameterize local demographic rates, and could help managers identify, before committing scarce field resources, which combination of timing, intensity and spatial coverage is likely to achieve a durable reduction in impact rather than a locally visible but demographically inconsequential one.

Several avenues for future work follow from these limitations. First, explicitly coupling cat dynamics with those of their prey, within a spatially explicit predator–prey framework, would be valuable: at Kerguelen, rabbits are the primary prey of cats, ahead of mice and birds, with substantial spatial and seasonal variation (Pontier et al. 2002). Such a predator–prey model would capture these fluctuations, make it possible to test how the timing of removals relative to prey availability affects cat predation on birds, and anticipate cascading effects of cat reduction on rabbit populations and vegetation. Second, incorporating individual heterogeneity in predation behaviour could improve the cost-efficiency of control operations: targeted removal of the most predatory individuals may outperform population-wide management (Barbraud et al. 2021; Blanchard et al. 2024). Finally, the current model accounts only for direct mortality, whereas cats may also induce sub-lethal, non-consumptive effects — such as stress responses that can affect the body condition and growth of breeding birds and chicks — that are not captured here (Creel 2018) although unlikely in the case of the feral cat - wandering albatross system in Kerguelen (Bourgoin et al. 2024, Cotton et al. 2026).

In conclusion, neither seasonal timing alone nor punctual culling pressure is sufficient to counteract density-dependent compensation in this feral cat population. Only a sustained and geographically continuous intensification of culling offers a realistic, evidence-based prospect of durably reducing feral cat impact on the native avifauna of Kerguelen, although the level of intensification that can actually be achieved will depend on the human and financial means available. More generally, our results illustrate how spatially explicit population modelling can help managers of oceanic islands move from intuitive, activity-based control toward sound, sustainable and demonstrably effective invasive predator management.

## Acknowledgments

This work was conducted at the Laboratoire de Biométrie et Biologie Évolutive (UMR CNRS 5558, Université Claude Bernard Lyon 1 / CNRS) as part of a Master 1 internship (École Pratique des Hautes Études, PSL University). We thanks Hugo Pichard, Charly Gicqueau, Mathéo Lhorlie, Mathieu Auneau, Thibault Noyes, Enora Cadoret, Constantin Unrug, Maxime Lebouteiller, Benjamin Pourchez, Céline Esprit, Ulrich Sanoner, Camille Renaud, Lucie Guittat, Simon Hachin, Emile Oudin and Aymeric Bodin for their help in collecting the data.

## Declarations

## Funding

This study received no specific external funding.

## Conflicts of interest

The authors declare no conflict of interest.

## Data availability

Model code and simulation outputs are available from the corresponding author upon reasonable request.

## Author contributions

Sébastien Devillard and Pierrick Blanchard conceived the study. Maé Justicia and Sébastien Devillard wrote the model according to the study design. Nicolas Guillerault and Clément Clasquin organised the field work and manage the team on the field. The first draft of the manuscript was written by Sébastien Devillard and all authors commented on previous versions of the manuscript. All authors read and approved the final manuscript.”

## Notes

### Competing Interest Statement

The authors have declared no competing interest.

