## Supplementary material for "Managing feral cats in an island ecosystem: a spatially explicit individual-based model of population dynamics for optimizing control operations"

**Electronic Supplementary Material**

This supplement provides the full parameter set of the spatially explicit individual-based model (SE-IBM) used in the main text (Table S1), the field-derived demographic and statistical parameters used to justify model assumptions and to define the management scenarios (Table S2), and the complete numerical results underlying Fig. 3 of the main text (Table S4).

### **Table S1**

*Full parameter set of the feral cat demographic model, values, units, roles and literature sources. Rows without an explicit literature source, or annotated "modelling hypothesis", denote assumptions made to reproduce dynamics documented qualitatively in the literature (see main text, Model implementation details) rather than values estimated directly from a cited source.*

| **Parameter** | **Module** | **Value** | **Unit** | **Role in the model** | **Source(s)** |
| --- | --- | --- | --- | --- | --- |
| Initial density | Initialization | 0.9 | cats/km² | Median of the density interval observed on Courbet | Say et al. (2002) |
| Carrying capacity (K) | Initialization / Survival | 2.42 | cats/km² | Saturation threshold / carrying capacity | Say et al. (2002); Blanchard et al. (2024); Pontier et al. (2005) |
| Male / female home range | Initialization | (M) 0.30–0.73 / (F) 0.10–0.25 | km² | Reference spatial extent (1:3 ratio from meta-analysis for females) | Derenne (1976); Martin et al. (2013); Nottingham et al. (2022); Pascal (1980) |
| Initial sex ratio | Initialization | 50/50 | – | Male/female balance at initialization | Derenne (1976); Pascal (1980); Van Aarde (1983) |
| Initial age structure | Initialization | Skewed toward 1–4 y | – | 71% of the population < 36 months at Kerguelen | Van Aarde (1983) |
| Initial proportion of multiparous females | Initialization | 60% | Proportion | Population already engaged in an annual reproductive cycle | Pascal (1980) |
| Minimum age at reproduction — normal (1) / low density (2) | Reproduction | (1) 12 / (2) 7 | Months | Entry into sexual maturity at 12 months, or earlier if d < 1.0 cat/km² | Derenne (1976); Pascal (1980); Nottingham et al. (2022) |
| Gestation length | Reproduction | 62–66 | Days | Delay between fertilization and parturition | Nutter et al. (2004); Pascal (1980) |
| Litter size — primiparous (P) / multiparous (M) | Reproduction | (P) 3.9 / (M) 4.3 | Kittens | Mean litter size (1 litter/y for primiparous, 2/y for multiparous) | Pascal (1980) |
| Gestation probability by age class (0–12 / 12–24 / 24–84 / 84–96 / ≥96 months) | Reproduction | (1) 0 / (2) 0.526 / (3) 1 / (4) 0.526 / (5) 0 | Probability | Non-fertile (1) / rising fertility (2) / peak fertility (3) / declining fertility (4) / infertile (5) | Barbraud et al. (2021); Van Aarde (1983) |
| Resource factor on gestation probability | Reproduction | 0.6–0.8 | Probability | Modulation by local prey availability (coast/interior gradient) | Derenne (1976) |
| Encounter bonus — male detected (1) / no male (2) | Reproduction | (1) 1.0 / (2) 0.3 | Factor | Baseline fertilization probability on contact (1) / rare fertilization by a roaming male (2) | Barbraud et al. (2021) (1); modelling hypothesis (2) |
| Male search radius | Reproduction | 1.5 | km | Mate-searching / reproductive roaming behaviour | Martin et al. (2013) (consistent with, not directly estimated from) |
| Male search-radius multiplier (d<0.5 / d<1.2 / d>1.2 cats/km²) | Reproduction | (1) ×4 / (2) ×3 / (3) linear decrease toward ×1 near K | – | Amplified roaming at low density (1)(2); reduced roaming near carrying capacity (3) | Modelling hypothesis |
| Survival — pre-weaning (1) / juvenile (2) / adult 1–5y (3) / adult >8y (4) | Survival | (1) 0.58 / (2) 0.21 / (3) 0.70–0.99 / (4) 0 | Annual probability | Pre-weaning mortality (1); post-weaning mortality (2); seasonally variable high survival (3); maximum natural longevity (4) | Pascal (1980); Van Aarde (1983); Santin-Janin (2010) |
| Adult survival resource multiplier | Survival | 0.9 + 0.1 × local resource value | – | Coast–interior survival gradient | Derenne (1976) |
| Low-density survival bonus threshold (1) / high-density survival penalty threshold (2) | Survival | (1) < 1.2 / (2) > 1.8 | cats/km² | Bonus reproducing the 55% growth rate observed during colonization (1); intraspecific competition penalty above current density (2) | Derenne (1976); Pascal (1980) (calibration); Say et al. (2002) (calibration) |
| Territoryless-male survival penalty | Survival | ×0.88 | Factor | Risks associated with movement through arid areas in winter | Derenne (1976) (calibration) |
| Minimum dispersal age | Dispersal | 12 | Months | Natal dispersal restricted to individuals ≥ 1 year | Derenne (1976); Pascal (1980) |
| Female relocation radius (1) / litter-loss detection radius (2) | Dispersal | (1) 1.0 / (2) 0.5 | km | Active search after litter failure (1); detection of surviving kittens near the mother (2) | Martin et al. (2013) (consistent with, not directly estimated from) (1); modelling hypothesis (2) |
| Home-range overlap tolerance — females (1) / males (2) / males–females (3) | Dispersal | (1) 50% / (2) 0% / (3) 90% | Proportion | Spatial tolerance (1); strict territoriality (2); buffer margin (3) | Derenne (1976) (1)(2); modelling hypothesis (3) |
| Territorial settlement attempts | Dispersal | 10 | Attempts | Behavioural plasticity in territory-seeking | Modelling hypothesis |
| Age increment per phase | Ageing | +2/12 | Years | Age increment proportional to the bimonthly time step | — |

### **Table S2**

*Field-derived parameters and statistical tests used to define the baseline culling assumptions (sex ratio, age structure) and the management scenarios (annual cull, detection rate, session effort), based on capture data collected across the seven Courbet management sites in 2024–2025.*

| **Parameter** | **Value** | **Role** | **Source** |
| --- | --- | --- | --- |
| Sex ratio of culled cats (male proportion), 2024–2025 | 54–69% male (95% CI); significant only at Sandwich | Justifies retaining a 50/50 sex ratio as the baseline culling assumption | Field data 2024–2025 |
| Age structure of culled cats — proportion juvenile | ≈22–50% at most sites; Pointe Suzanne 14% (95% CI: 10–19%); Ratmanoff 100% adults (n = 13) | Justifies a ≈1/3 juvenile proportion incorporated uniformly into the model | Field data 2024–2025 |
| Homogeneity of captures between sites | Kruskal–Wallis H = 8.27; p = 0.08 | Justifies not distinguishing management sites individually in the model | Field data 2024–2025 |
| Homogeneity of captures between phases | Kruskal–Wallis H = 3.66; p = 0.60 | Justifies a uniform distribution of culling effort between phases in the model | Field data 2024–2025 |
| Spatio-temporal heterogeneity of captures (site × phase) | χ² = 165.84 and 295.68; p < 2.2 × 10⁻¹⁶ | Documents distinct seasonal capture profiles between sites, without affecting the global model parameterization | Field data 2024–2025 |
| Annual cull, current field protocol | 327 cats/year (≈46.7 cats/site/year) | Basis for the REF scenario and for the S1 single-quota scenarios (≈46 cats/site) | Field data 2024–2025 |
| Detection (capture) rate | 80% | Proportion of cats present in the management site actually captured, given mobility constraints and trap limitations | Field data; consistent with Nogales et al. (2004) |
| Session 1 effort (Feb–Mar, 4 days) | 10.4 captures/site | Proportional allocation of annual effort across the three field sessions | Field data 2024–2025 |
| Sessions 2–3 effort (7 days each) | 18.2 captures/site each | Proportional allocation of annual effort across the three field sessions | Field data 2024–2025 |

### **Table S3**

*Full numerical results (mean final density at year 10, 95% confidence interval, and percentage change relative to the unmanaged baseline and to the current field protocol, REF) for all 19 simulated scenarios plus the two references, based on 99 stochastic replicates per scenario. Underlies Fig. 3 of the main text.*

| **Scenario** | **Final density (cats/km²)** | **95% CI** | **% vs. baseline** | **% vs. REF** |
| --- | --- | --- | --- | --- |
| Baseline (no management) | 0.983 | 0.933–1.050 | — | +1.1% |
| REF (current field protocol) | 0.972 | 0.918–1.037 | –1.1% | — |
| S1-P1 (Sep–Oct) | 0.974 | 0.930–1.034 | –0.9% | +0.2% |
| S1-P2 (Nov–Dec) | 0.972 | 0.927–1.021 | –1.1% | 0.0% |
| S1-P3 (Jan–Feb) | 0.978 | 0.934–1.039 | –0.5% | +0.6% |
| S1-P4 (Mar–Apr) | 0.969 | 0.934–1.024 | –1.4% | –0.3% |
| S1-P5 (May–Jun) | 0.979 | 0.937–1.030 | –0.4% | +0.7% |
| S1-P6 (Jul–Aug) | 0.970 | 0.923–1.031 | –1.3% | –0.2% |
| S2 (diffuse 1%/phase, all phases) | 0.813 | 0.716–0.893 | –17.3% | –16.4% |
| S3-P1 (background + 5% peak, Sep–Oct) | 0.584 | 0.488–0.684 | –40.6% | –39.9% |
| S3-P2 (background + 5% peak, Nov–Dec) | 0.583 | 0.473–0.683 | –40.7% | –40.0% |
| S3-P3 (background + 5% peak, Jan–Feb) | 0.584 | 0.482–0.683 | –40.6% | –39.9% |
| S3-P4 (background + 5% peak, Mar–Apr) | 0.544 | 0.462–0.626 | –44.7% | –44.0% |
| S3-P5 (background + 5% peak, May–Jun) | 0.585 | 0.487–0.662 | –40.5% | –39.8% |
| S3-P6 (background + 5% peak, Jul–Aug) | 0.579 | 0.493–0.667 | –41.1% | –40.4% |
| S4 (1% background + field protocol P3–P5) | 0.759 | 0.668–0.841 | –22.8% | –21.9% |
| S_rate 5% (uniform 5%/phase) | 0.109 | 0.079–0.143 | –88.9% | –88.8% |
| S_rate 8% (uniform 8%/phase) | 0.016 | 0.009–0.025 | –98.4% | –98.4% |
| S_rate 10% (uniform 10%/phase) | 0.006 | 0.004–0.008 | –99.4% | –99.4% |
